# Phage-enabled steering of bacterial pathogens to reduced virulence

**DOI:** 10.64898/2026.12.17.774906

**Authors:** Julie D. Pourtois, Jacopo Marchi, Joshua S. Weitz

## Abstract

Phage offer an alternative approach to treat bacterial infections resistant to chemical antibiotics. Although phage therapy can clear acute infections in immunocompetent hosts, clearance is more challenging in chronic infections. In such cases, clinical studies increasingly suggest an alternative treatment paradigm in which phage select for bacterial mutants with reduced virulence thereby improving treatment outcomes even without pathogen elimination. Motivated by these clinical findings, we propose a theory of phage-induced steering of bacterial virulence. We develop a mathematical model of an in vivo infection caused by bacterial strains with full or attenuated virulence and with varying phage sensitivity. We use this model to assess how selection of phage traits can steer the bacterial community towards the attenuated variant, defined here as a slower-growing or otherwise less inflammatory phenotype. Via a combination of simulations and theory, we show that phage that target virulent bacteria and that can also weakly infect attenuated bacteria lead to robust steering towards reduced virulence. Competitive release of attenuated bacteria relies on the collapse of virulent bacteria from infection by phage, which are sustained through weak phage infection of attenuated bacteria. In contrast, phage that only target virulent bacteria are eliminated before steering completes. In multi-strain pathogen communities, we find that phage steering remains possible but its effectiveness is shaped by phage sensitivity among attenuated mutants in the population. Together these results highlight opportunities to leverage seemingly undesirable, off-target infections by phage to enable improved clinical outcomes while also identifying challenges in treating complex bacterial infections.

## 1 Introduction

Multidrug-resistant (MDR) bacterial infections are a significant cause of mortality and morbidity in the US and globally, even as the pace of antibiotic drug development has slowed [1, 2, 3, 4]. In response, bacteriophage are increasingly used as part of alternative or combination approaches to treat MDR pathogens [5, 6, 7]. Lytic bacteriophage are obligate intracellular parasites that adsorb to bacteria, inject their genetic material, replicate intracellularly, and then lyse the infected cell leading to the release of progeny virions. Phages are self-limiting: as bacteria are killed by phages, it becomes harder for progeny phages to find new hosts. Phage infection exerts selective pressure on the bacterial population, potentially leading to the proliferation of phage-resistant bacterial mutants and therapeutic failure. Phage therapeutic success can be enhanced given the presence of synergistic effects, e.g., with the immune system or via combined application with antibiotics [8, 9, 10, 11, 12, 13]. Elimination remains challenging, especially in immuno-compromised patients and in chronic infections in which antibiotic-resistant pathogens are often present before therapy [14].

Phage-driven selection of bacterial mutants with reduced virulence is gaining interest as an alternative therapeutic goal in chronic infections [15]. This interest is motivated by the observation of clinically relevant tradeoffs between phage resistance and virulence during phage therapy. In a cohort of nine patients with cystic fibrosis, personalized phage therapy led to a decrease in median bacteria density of nearly three orders of magnitude after 30 days, with a decrease in antibiotic resistance and virulence factors in some patients including pyocyanin, elastase activity and attachment to epithelial cells [16]. This decrease in bacterial density and virulence after phage therapy was associated with an increase in lung function. In a retrospective analysis of 100 phage therapy cases across a wider range of infection types, 17% of patients showed clinical improvement without bacterial eradication [5]. Complete steering of the pathogen population towards lower-virulence variants is hard to achieve. For example, virulent, phage-sensitive pathogens can sometimes be isolated after phage therapy [5, 16] and evolution of phage resistance may unexpectedly increase virulence rather than decrease it (via a ‘trade-up’ rather than ‘trade-off’) [17]. The increasing evidence that phage therapy reshapes pathogens’ phenotypes while leading to inconsistent treatment outcomes calls for experimental work and quantitative models addressing what bacteria, phage and immunity characteristics could facilitate phage steering.

Existing experimental evidence provide some mechanistic insights into how phage steering might work. Evolutionary trade-offs occur when therapeutic phages target structures affecting virulence factors. Phage-antibiotic synergy, where resistance to phages comes at the cost of susceptibility to antibiotics, has been observed both in vitro and in vivo successfully controlling populations of *Acinetobacter baumannii* [18, 19]. This synergy often rely on phages targetting antibiotic efflux pumps. For example, the use of phage U136B, which targets the efflux pump protein TolC in *E. coli*, can select for bacteria with decreased antibiotic resistance [20]. Phages can also target receptors linked to virulence to steer bacterial populations towards phenotypes with higher clearance rate by the immune system, lower motility, lower capacity for biofilm formation or host invasion, or that cause lower inflammation, resulting in better clinical outcomes independently of bacterial clearance. These virulence-associated receptors include motility structures like the flagellum or the type IV pili, and other cell surface structures, like the LPS O-antigen, that control growth and visibility to the immune system [21, 22].

Motivated by these findings, we set out to develop a theoretical framework to guide phage selection for therapeutic steering of bacterial phenotypes. To this end, we extend a tri-partite mathematical model of an in vivo infection representing the interactions of virulent bacteria, phage, and the eukaryotic host innate immune response [12, 13]. We introduce “attenuated” bacterial mutants with reduced fitness, parametrized here as having a lower growth rate or a higher clearance rate by immune cells, and investigate the conditions that allow for phage-induced steering towards this attenuated phenotype. We show that phage with a broad range that can infect attenuated bacteria (albeit at a lower rate) are more robust at shifting phenotypes than specialist phages that exclusively target the virulent bacteria. Accounting for a heterogeneous population of pathogens with different phage susceptibility we further show that the presence of certain pathogen variants may have drastic effects on the phage steering treatment, highlighting the importance of adapting therapy strategies to the population composition of pathogen communities.

## 2 Results

We model phage treatment of a population of virulent bacteria *B*_*V*_ and mutant attenuated bacteria *B*_*A*_ (Figure 1A). The infection dynamics take place within the eukaryotic host and trigger an innate immune response, with recruitment of immune cells *I* that kill bacteria. We assume that attenuated bacteria are less fit than virulent bacteria in the absence of phage. In the context of this model, this implies that the relative growth rate *λ* = *r*_*A*_*/r*_*V*_ is larger than the relative immune clearance rate, *γ* = *κ*_*A*_*/κ*_*V*_ (Figure 1B, see formal analysis in Section 4.2). We focus on phages with a lower infection effectiveness on the attenuated phenotype than on the virulent phenotype, modeled here as a reduction in adsorption rate for attenuated bacteria. Therefore, we assume an implicit evolutionary trade-off between phage susceptibility and virulence. The full model description and parameters are available in Section 4.1. Here we address how the choice of phage candidates with different adsorption rates to the virulent and attenuated bacteria affect dynamical outcomes (Figure 1C).

**Figure 1:**
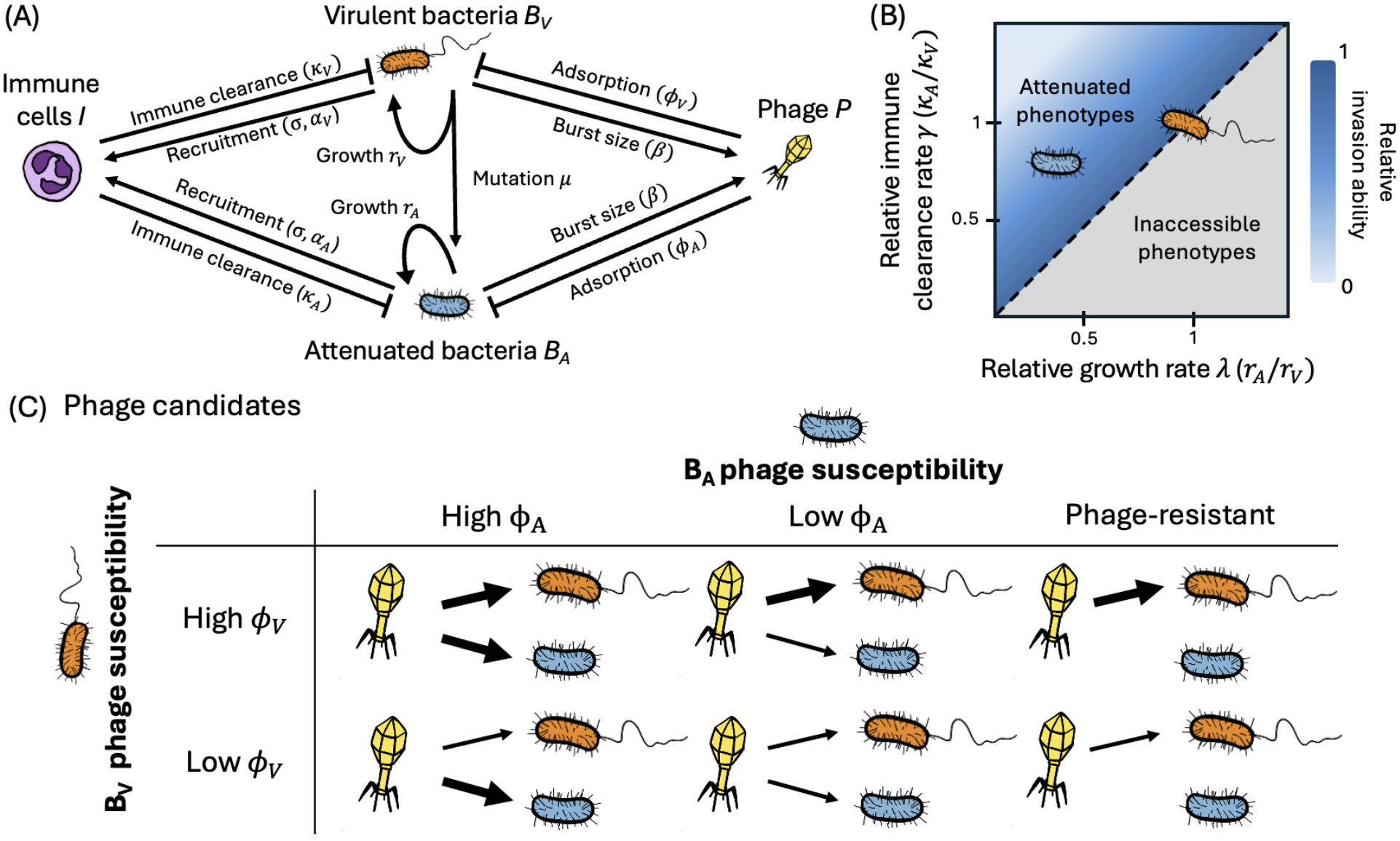
Model description. **(A)** Schematic of model including virulent bacteria *B*_*V*_, attenuated bacteria *B*_*A*_, phage *P*, and the innate immune response *I*. Attenuated bacteria arise through mutation of virulent bacteria. Phage are produced through infection and lysis of bacteria. Immune cells are recruited when bacteria are present. Bacterial susceptibility to immune cells and phages is modulated by *κ* and *ϕ* respectively. **(B)** Phenotypic space across growth and immune killing rates of attenuated bacteria relative to virulent ones. The virulent population *B*_*V*_, defined as adapted to the phage-free infection environment, is shown in orange. Our reference phenotype for attenuated bacteria, shown in blue, cannot invade the pathogen population before treatment, as shown formally in Section 4.2. **(C)** We consider phage candidates for phage therapy with high to low adsorption to virulent bacteria and with high to no adsorption to attenuated bacteria.

First, we consider the case where therapeutic phage have high adsorption rates to the virulent population. In this case, phage drive *B*_*V*_ below the threshold where the immune system can clear the infection (Figure 2A), consistent with prior modeling [12, 13] and in vivo experiments [11]. In this regime, attenuated bacteria *B*_*A*_ briefly increase in density when phage are first introduced. After phage reach a high density by replicating on the initial large *B*_*V*_ population, bacteria are suppressed by phage and the immune system together. Phage are subsequently lost with time as a result of the elimination of *B*_*V*_ and *B*_*A*_ populations. Elimination requires a high adsorption rate of therapeutic phage to virulent bacteria that may not be accessible in practice. As a result, next we consider the case where therapeutic phage are less effective generalists, such that phage adsorption to attenuated bacteria remain comparable but lower than that on virulent bacteria (and both are below biophysical limits). In this case, phage cannot eliminate virulent bacteria. Moreover, because phage continue to infect and lyse attenuated bacteria, then attenuated bacteria are only partially released from ecological competition with virulent strains (Figure 2B). The virulent population *B*_*V*_ then coexists with phage long-term and attenuated mutants remain at low densities.

**Figure 2:**
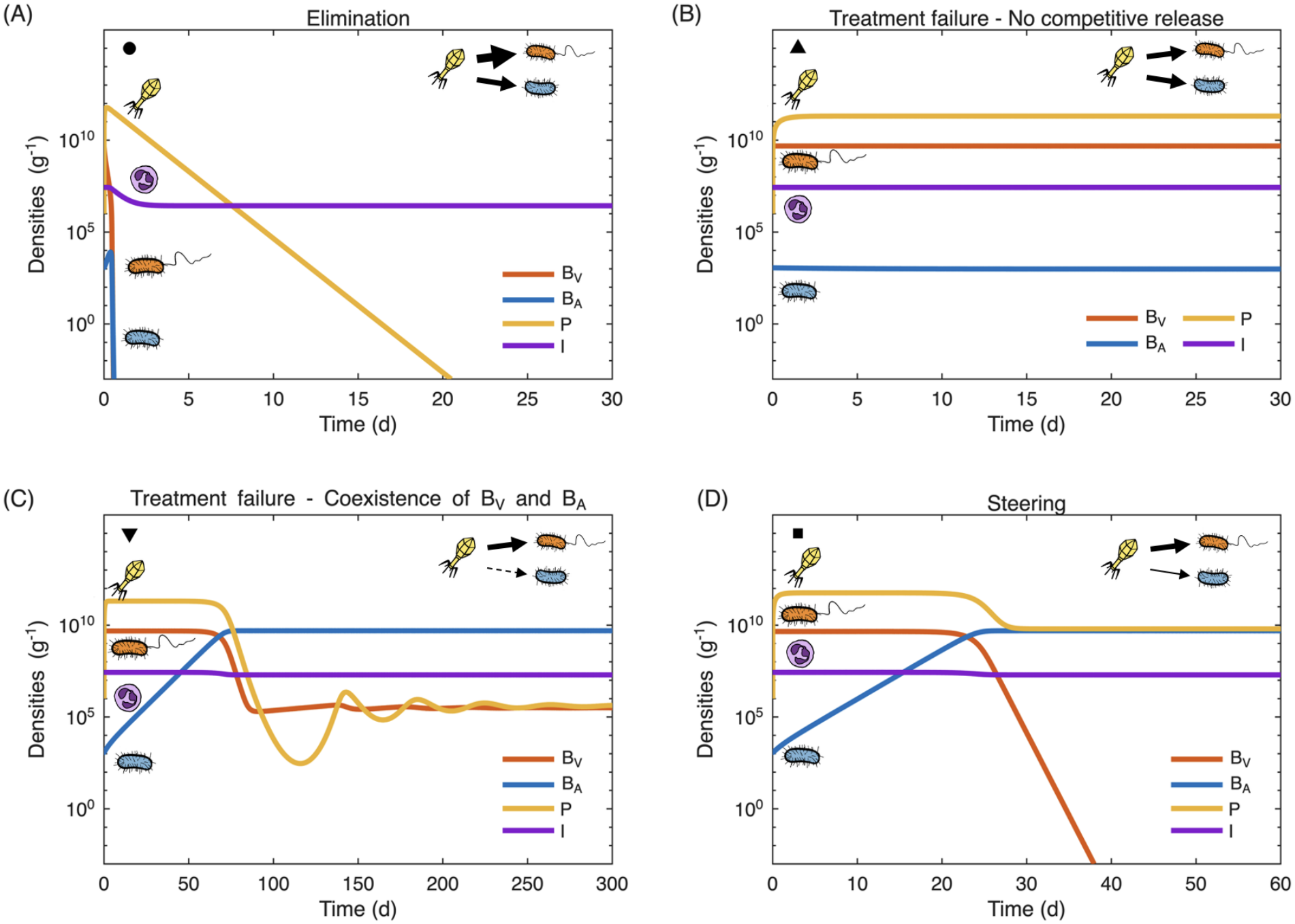
Dynamics of phage treatment outcomes driven by adsorption rates *ϕ*_*V*_ and *ϕ*_*A*_. **(A)** High adsorption rate to virulent bacteria results in elimination of all bacteria (*ϕ*_*V*_ = 10^−7^g h^−1^, *ϕ*_*A*_*/ϕ*_*V*_ = 0.01). **(B)** Lowering adsorption to *B*_*V*_ with high relative adsorption to *B*_*A*_, phage-susceptible attenuated bacteria cannot invade virulent bacteria *B*_*V*_, leading to failed steering and coexistence between *B*_*V*_ and ineffective phage (*ϕ*_*V*_ = 2 × 10^−9^ g h^−1^, *ϕ*_*A*_*/ϕ*_*V*_ = 0.6). **(C)** With very low relative adsorption to *B*_*A*_, phage-resistant attenuated bacteria cannot sustain the phage population long enough for it to eliminate *B*_*V*_, resulting in coexistence of *B*_*V*_,*B*_*A*_ and *P* (*ϕ*_*V*_ = 2 × 10^−9^ g h^−1^, *ϕ*_*A*_*/ϕ*_*V*_ = 10^−5^). **(D)** Partial phage susceptibility of attenuated bacteria results in steering towards attenuated bacteria (*ϕ*_*V*_ = 6 × 10^−9^ g h^−1^, *ϕ*_*A*_*/ϕ*_*V*_ = 0.01). Black symbols (◼, ▴, ●, ▾) link dynamics shown here to parameters values in Figure 3.

These findings suggest an alternative approach: using asymmetries in adsorption to shape dynamical outcomes, such that the adsorption rate of phage to virulent bacteria is far greater than adsorption to attenuated bacteria. When phage have a very low adsorption rate to attenuated bacteria (e.g., in this case *ϕ*_*A*_ ≤ 10^−5^ × *ϕ*_*V*_ ), we find that attenuated bacteria are able to invade virulent bacteria and slowly grow to high densities, while virulent bacteria density initially decreases (Figure 2C). The adsorption rate to attenuated bacteria is so low, however, that there are insufficient infections to sustain the phage population.

Phage density therefore decreases, reducing the competitive advantage of attenuated bacteria in the absence of phage while virulent bacteria still present in the population can then regrow. As a consequence, attenuated bacteria, virulent bacteria and phage coexist at intermediate to high densities long-term. Note that treatment can also fail for the same reasons when attenuated bacteria are fully resistant to phage (Figure S1). This finding led us to hypothesize that the relative adsorption rate of phage to virulent vs. attenuated bacteria could have qualitative effects on therapeutic outcome.

Next, we explore dynamics associated with an intermediate adsorption rate to attenuated bacteria (e.g., attenuated bacteria exhibit partial phage susceptibility, *ϕ*_*A*_ = 0.01 × *ϕ*_*V*_ ). In this case, attenuated bacteria *B*_*A*_ increase in density in the initial weeks post-treatment, approach carrying capacity, and begin to out-compete virulent bacteria that remain subject to continued phage infection and lysis. Because phage continue to replicate on attenuated bacteria (even if less efficiently), the presence of the off-target infection and lysis of the attenuated bacterial population provides protection against the re-emergence of the virulent population and, ultimately, leads to successful steering (Figure 2D). Together these findings produce an intriguing observation: successful steering depends on partial susceptibility of the attenuated phenotype to the phage rather than on using specialist phage that are unable to infect and lyse attenuated bacteria. An intermediate phage adsorption rate to the attenuated bacteria is thus expected to produce better clinical outcomes than in cases where attenuated bacteria are either wholly susceptible or resistant to the therapeutic phage.

Motivated by these findings, we mapped treatment outcomes across a range of adsorption rates to virulent and attenuated bacteria for immunocompetent and immunocompromised patients. Figure 3 shows what combinations of *ϕ*_*V*_ and adsorption rate ratio *ϕ*_*A*_*/ϕ*_*V*_ lead both bacteria types to elimination, *i*.*e*. below a threshold *T* = 10^3^ CFU *g*^−1^ (green region in Fig. 3). As expected from prior analysis of monophage treatment efficacy against multi-strain pathogens [12], high adsorption rate to virulent bacteria results in total bacteria elimination regardless of *ϕ*_*A*_ in immunocompetent hosts (Figure 3A). In immunocompromised hosts, elimination only occurs for high *ϕ*_*V*_ and *ϕ*_*A*_ (Figure 3B). When treatment fails to eliminate all bacteria types, some parameters combination can still drive *B*_*V*_ alone below the elimination threshold (blue region in Fig. 3), which we identify as a successful steering treatment. Certain phage traits can also lead to a failed treatment where *B*_*V*_ is not eliminated (orange region in Fig. 3). We find a minimum adsorption rate to virulent bacteria (*ϕ*_*V*_ ≈ 10^−10^ *g h*^−1^) below which phage are so inefficient against either bacterium that no steering is possible. With more effective phage, even though the infection cannot be cleared, steering can be achieved for intermediate values of the relative adsorption rate *ϕ*_*A*_*/ϕ*_*V*_, with the attainable steering range increasing with *ϕ*_*V*_ . Furthermore, our numerical investigation reveals that a small range of adsorption rates *ϕ*_*V*_ just below elimination allows for steering in the limit of vanishing *ϕ*_*A*_*/ϕ*_*V*_ due to rapid extinction of *B*_*V*_ (see also Figure S1). We also find that lower adsorption rates to *B*_*V*_ increase the time required for steering, which underscores that steering strategies are expected to have a stronger impact in chronic infections (Figure S2). Not all failure scenarios are equal with respect to the equilibrium density of virulent bacteria, highest for low *ϕ*_*V*_ and high relative *ϕ*_*A*_*/ϕ*_*V*_, which favor virulent bacteria *B*_*V*_ and lead to the worst possible treatment outcomes (Figure S3). We find that the adsorption rate requirements for successful steering hold for immunocompromised hosts as well (Figure 3B) – while noting that in these cases, phage-induced elimination is almost entirely inaccessible.

**Figure 3:**
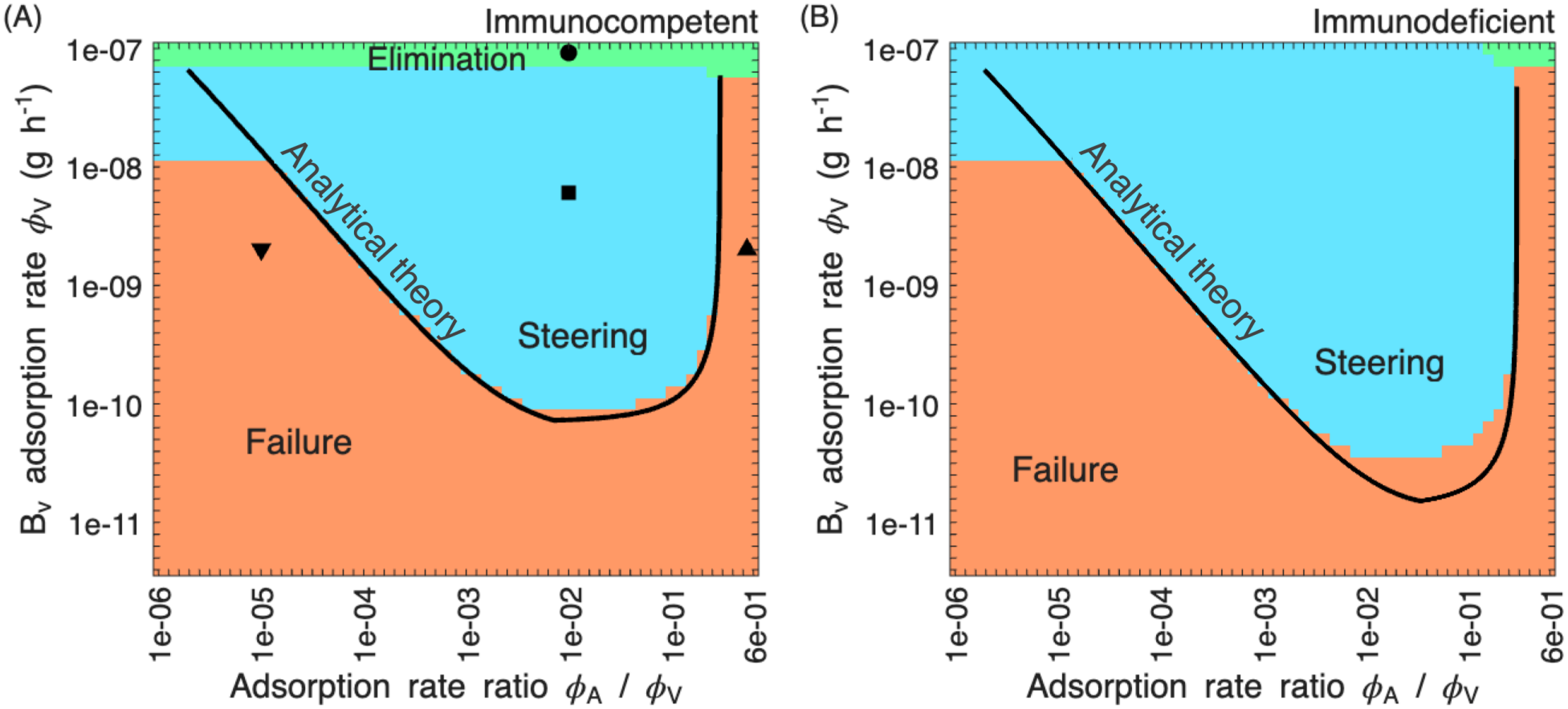
Steering is facilitated by partial resistance of the attenuated bacteria. Simulation of long-term treatment outcomes across adsorption rate to virulent phenotype and adsorption rate ratio. Elimination is defined as both bacterial densities below 10^3^ CFU *g*^−1^, while steering occurs when the attenuated bacteria population alone is present above 10^3^ CFU *g*^−1^ and failure occurs when the virulent phenotype remains present above 10^3^ CFU *g*^−1^ at the end of the simulation. Simulations were run for 200,000 hours, corresponding to more than 8000 days, and with a threshold extinction of 10^−3^ CFU *g*^−1^. Outcomes at day 30 and day 300 are shown in Figure S2. The analytical solution for the minimum adsorption rate *ϕ*_*V*_ required for steering is shown with a black line (see Eq. 10). The colored regions denote the outcome from simulations, classified in terms of therapeutic faiure, steering, and bacterial elimination. Black symbols (◼, ▴, ●, ▾) show parameter values corresponding to the dynamics in Figure 2. **(A)** Treatment outcomes for an immunocompetent host (*κ*_*V*_ = 3.7 × 10^−7^ g cell^−1^ h^−1^). **(B)** Treatment outcomes for an immunocompromised host (*κ*_*V*_ = 7 × 10^−8^ g cell^−1^ h^−1^).

We derive an analytical approximation for the steering condition as a function of model parameters. Our perturbative analysis in Methods section 4.3 and in the Supplementary Text addresses the conditions for *B*_*A*_ to proliferate after phage treatment initiation and to subsequently drive *B*_*V*_ below the elimination threshold. The steering condition in Eq. (10) *ϕ*_*V*_ *> ϕ*_min_ are expressed in terms of the minimum *ϕ*_*V*_ needed for steering: *ϕ*_min_ (solid line in Fig. 3). In the region of validity of our asymptotic steady-state solution, the analytical steering condition matches results from our long-term simulations (details in Section 4.3, Figure 3). Note that the theoretical minimum adsorption rate *ϕ*_*V*_ is slightly lower than those realized within in vivo simulations of immunocompromised hosts (Figure 3B) because simulations do not reach steady-state within a clinically relevant time course due to slow dynamics at low adsorption rate *ϕ*_*V*_ . The analytical derivation highlights how steering success is limited by the ability of attenuated bacteria to grow as phage are introduced, provided by the phage-induced selection advantage which needs to exceed the baseline fitness advantage of the virulent type. This contributes a factor 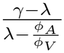 to *ϕ*_min_ in Eq. (10), with 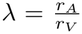 and 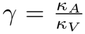. Therefore, when the phage-induced killing of attenuated bacteria relative to the virulent ones, 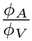, increases to be comparable to the relative growth of attenuated bacteria *λ*, phage cannot steer the pathogen population composition towards attenuated variants – corresponding to the sharp transition to failure on the right of the phase diagrams. As we decrease the adsorption rate to attenuated bacteria so that 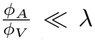, steering is possible provided that phage combined with the immune action can reduce the density of *B*_*V*_, releasing the competition for resources and allow *B*_*A*_ to grow – term proportional to 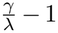 in Eq. (11) when 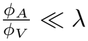. When 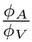 decreases even further, the steering success range shrinks as attenuated bacteria fail to sustain phage at a density that can control the virulent type above the clearance threshold *T* – represented by the term 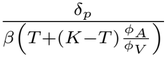 in Eq. (11), balancing phage decay *δ*_*p*_ and phage production on the bacteria population, namely *T* virulent bacteria and *K* − *T* attenuated bacteria. The minimum phage population required for steering is reduced with increasing *ϕ*_*V*_, in turn enabling positive outcomes for lower *ϕ*_*A*_*/ϕ*_*V*_, as described above and shown in Figure 3. Our analytical description allows us to extrapolate how the phenotype of attenuated bacteria, described by growth rate and immune clearance rate, changes the steering success condition. As prefaced above, the range of adsorption parameters that allows for steering increases as attenuated bacteria turn out to be more competitive either by increasing the relative growth rate *λ* or by decreasing the relative clearance rate *γ*, lowering the fitness advantage that phages must provide for steering (Figure S4).

Finally, we ask how bacterial heterogeneity affects steering. Heterogeneity is represented as the presence of multiple attenuated bacteria populations with different phenotypes, albeit sharing the same set of tradeoffs. We assume a population composed of three phenotypes: virulent bacteria *B*_*V*_, attenuated bacteria *B*_*A*1_ and one of four different phenotypes *B*_*A*2_, *B*_*A*3_, *B*_*A*4_ and *B*_*A*5_. Bacteria *B*_*A*2_ and *B*_*A*3_ have the same adsorption rate as *B*_*A*1_, but a higher growth rate or a lower immune clearance rate respectively (Figure 4A). We set the adsorption rate of phages to *B*_*V*_ and to these three *B*_*A*_ mutants so that steering occurs when each mutant is present on its own with *B*_*V*_ . When paired with another attenuated bacteria, we find that the attenuated bacteria with the higher growth rate or lower immune clearance rate gets steered to a higher density and would eventually drive the other one extinct after a very long time (Figure 4B,C). The change in growth rate results in a larger difference than a proportional change in immune clearance rate, which can be explained by the saturating immune clearance rate. Bacteria *B*_*A*1_, *B*_*A*4_ and *B*_*A*5_, on the other hand, have the same relative growth rate and immune clearance rate but different adsorption rates (Figure 4D). When present individually with *B*_*V*_, *B*_*A*4_ and *B*_*A*5_ fail to steer, either coexisting with *B*_*V*_ at a high density or failing to invade altogether, respectively. While *B*_*A*1_ is steered by phages on its own, the presence of *B*_*A*4_ prevents steering and leads to coexistence of all bacteria and phages (Figure 4E). In contrast, *B*_*A*1_ can still be steered when *B*_*A*5_ is present, as *B*_*A*5_ simply goes extinct (Figure 4F). In summary, the composition of heterogeneous pathogen populations, presenting multiple bacterial mutants with different phenotypes may impact phage steering outcomes.

**Figure 4:**
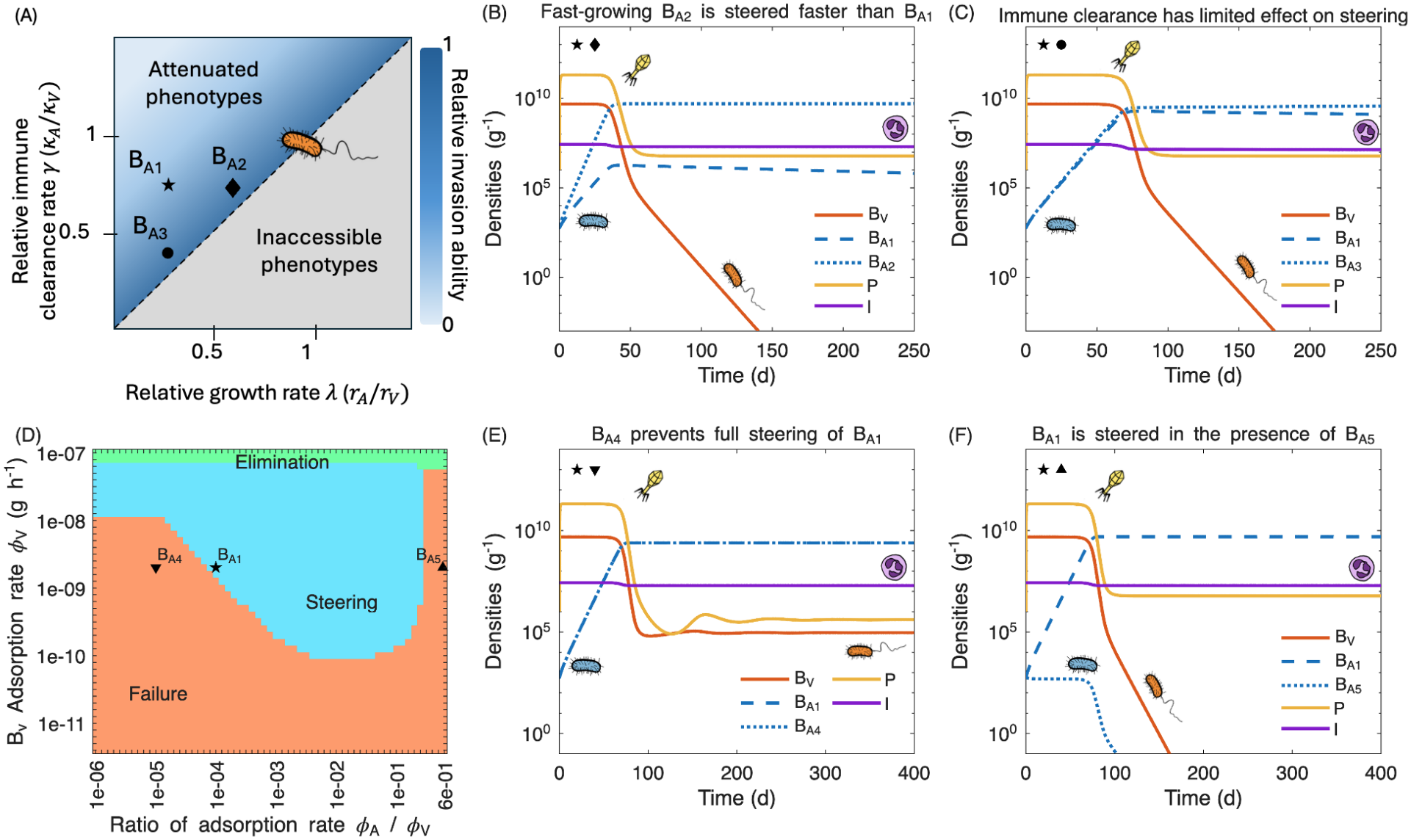
Treatment outcome is shaped by population heterogeneity. **(A)** Bacterial population may be composed of multiple mutants with different grow rates or immune clearance rates. **(B)** Attenuated bacteria with the highest growth rate get steered faster and to higher density everything else being equal. Bacteria with a lower growth rate eventually go extinct. **(C)** Attenuated bacteria with the lowest immune clearance rate get to slightly higher density. **(D)** Bacterial population may be composed of multiple mutants with different adsorption rates. **(E)** Presence of mutant with a low adsorption rate (*B*_*A*4_) may prevent steering of otherwise steerable mutant (*B*_*A*1_). **(F)** Attenuated bacteria *B*_*A*1_ can outcompete *B*_*V*_ despite presence of mutant *B*_*A*5_ with high adsorption rate.

## 3 Discussion

The current phage therapy paradigm centers elimination of a bacterial population with phage. However, this treatment model falls short for chronic infections and infections in immunocompromised patients. Recently, observed tradeoffs between phage resistance and virulence traits [5, 16] raised the possibility of using phage to steer bacteria phenotype towards low virulence. Here, we develop a theoretical framework including virulent and attenuated phenotypes to explore how phage characteristics affect phage treatment outcomes. Consistent with prior work, very high adsorption rates in immunocompetent hosts result in the elimination of all phenotypes [11, 12]. Such conditions are often not achievable in practice. Instead, we find that phenotype steering is facilitated by phage that infect and lyse attenuated bacteria, albeit inefficiently, rather than the use of phage that are specialists against virulent bacteria alone or that target virulent and attenuated bacteria at similar levels. This asymmetry in specialization helps to maintain a phage population and protects against the reemergence of virulent bacteria. Steering then occurs due to the competitive advantage of attenuated bacteria compared to virulent bacteria in the presence of phages (i.e, similar to ecological theories of competitive release [23, 24, 25]).

Our results show that the dynamical outcomes of phage therapy can result in the elimination of virulent strains and the domination of attenuated strains or the coexistence between attenuated and virulent bacteria. Therapeutic outcomes are shaped by phage host range, quantitative infection traits, and the complexity of the preexisting bacterial community. In extending our model to multiple bacterial strains with varying phage susceptibility [26], we find that coexistence, rather than steering, is more likely. The coexistence of bacteria with different degrees of phage susceptibility after phage treatment is consistent with in vitro and in vivo studies finding the emergence of mixed-susceptibility populations after phage exposure [27, 28, 5, 16]. In particular, Gaborieau et al. report 41% and 38% resistant clones in vitro after 4h and in vivo in mice after 48h, respectively [28]. Heterogeneous susceptibility is also observed at longer time scales in phage therapy of human patients after 23 days on average [16]. The coexistence of susceptible and resistant bacteria raises the question of how much of a decrease in virulent bacteria is sufficient to improve clinical outcomes, which may vary with each patient and the particular infection-associated symptoms. Relatively large remaining populations of susceptible virulent bacteria may also enable easier reversals of phenotype shifts when phage treatment stops.

This modeling framework of phage-induced phenotype steering comes with caveats. We include realistic assumptions for phage-bacteria interactions in vivo but limit some complexity in phage therapy regimen and phage-immunity interactions for tractability. In particular, long term results from our model are limited by the lack of adaptive removal mechanisms for phages and a single phage dosing regimen. During phage therapy, phages are neutralized at the infection site by rapid innate immune responses [29], as well as by antibodies in an adaptive response that typically occurs over multiple weeks [30], in addition to being removed from the bloodstream by phagocytes in the liver and spleen. Depending on the route of administration, phages fall below detection relatively quickly, and are usually administered at multiple times. Including adaptive immune responses to phages, structured phage administration regimens, and spatially explicit therapy dynamics [31] would increase the applicability of our model to phage therapy design.

This work is a first step towards developing predictive models to guide phage selection for phage-driven phenotypic steering of chronic infections. Our findings highlight different constraints for phage steering compared to an elimination-centered approach: we find that weak targeting of the attenuated steering target can paradoxically lead to better long-term outcomes. Testing these findings will require shifting experimental focus towards partial phage susceptibility, which is typically not reported in the literature. In addition, the incorporation of explicit tradeoffs between phage susceptibility and virulence traits will be essential to bridging theory with in vivo data and to optimize regimen design and phage selection for effective steering.

## 4 Methods

### 4.1 Model

The nonlinear population dynamic model describes the interactions between virulent and attenuated bacteria (*B*_*V*_ and *B*_*A*_), phages *P*, and the innate immune response *I* (Figure 1A). The growth of virulent and attenuated bacteria follows a logistic function, with a maximum growth rate of *r*_*V*_ and *r*_*A*_ respectively and carrying capacity *K*. A fraction *µ* of replicating virulent bacteria *B*_*V*_ mutates into attenuated bacteria *B*_*A*_. Phage *P* introduced during treatment infect and kill both *B*_*V*_ and *B*_*A*_ with adsorption rate of *ϕ*_*V*_ and *ϕ*_*A*_ respectively. Infections are governed by a nonlinear rate proposed in previous in vivo treatment models [11, 12] and mimicking Michaelis-Menten reaction kinetics [32, 33], with a half-saturation constant *h*_*p*_.

Extensions to models with explicit treatment of infected cells is considered in the Supplementary Information and yields similar qualitative results (Figure S5). Both bacterial populations are removed by immune cells following a saturating function of the total bacterial population *B* = *B*_*V*_ + *B*_*A*_ at a removal rate *κ*_*V*_ and *κ*_*A*_ with saturation constant *h*_*k*_, and have per-capita loss *δ*_*V*_ and *δ*_*A*_. The full model equations are:

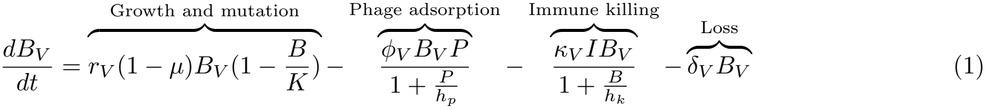

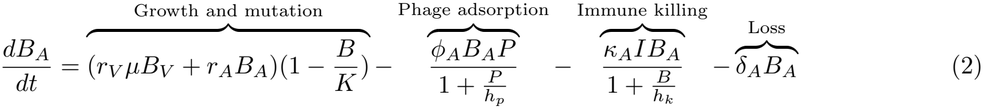

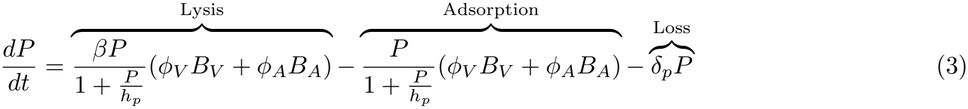

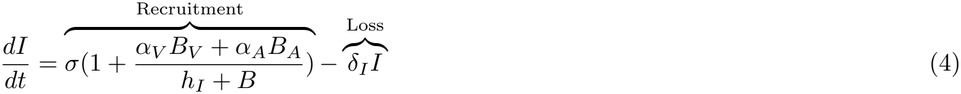

Attenuated bacteria *B*_*A*_ may differ from virulent bacteria *B*_*V*_ through their growth rate *r*_*A*_, loss rate *δ*_*A*_, clearance rate by immune cells *κ*_*A*_, immune cell recruitment rate *α*_*A*_ and adsorption rate *ϕ*_*A*_. We set 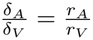 and 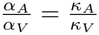so that fitness solely depends on 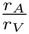 and 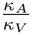. We further assume that attenuated bacteria have a lower invasion ability than virulent bacteria due to a lower relative growth rate, higher relative immune killing rate or both, else they would replace *B*_*V*_ before phage treatment (Figure 1B). Phenotypes with the same invasion ability as *B*_*V*_ are drift limited and are not considered in our analysis. Default parameter values are available in Table 1.

**Table 1:** Default parameter values. Parameter values were obtained from previous models of phage treatments [11, 12, 13].

| **Description** | **Parameter** | **Value** | **Unit** |
|---|---|---|---|
| Growth rate, *B<sub>V</sub>* | *r<sub>V</sub>* | 1 | h<sup>−1</sup> |
| Growth rate ratio, *B<sub>A</sub>* to *B<sub>V</sub>* | *λ* = *r<sub>A</sub>*/*r<sub>V</sub>* | 0.3 |  |
| Carrying capacity | *K* | 5 × 10<sup>9</sup> | CFU g<sup>−1</sup> |
| Mutation probability per replication | *μ* | 5 × 10<sup>−8</sup> |  |
| Adsorption rate, *B<sub>V</sub>* | *ϕ<sub>V</sub>* |  | g PFU<sup>−1</sup> h<sup>−1</sup> |
| Adsorption rate ratio, *B<sub>A</sub>* to *B<sub>V</sub>* | *ϕ<sub>A</sub>*/*ϕ<sub>V</sub>* |  |  |
| Adsorption half-saturation constant | *h<sub>p</sub>* | 1.5 × 10<sup>7</sup> | PFU *g*<sup>−1</sup> |
| Immune clearance rate, *B<sub>V</sub>* | *κ<sub>V</sub>* | 3.7 × 10<sup>−7</sup> | g cell<sup>−1</sup> h<sup>−1</sup> |
| Immune clearance rate ratio, *B<sub>A</sub>* to *B<sub>V</sub>* | *γ* = *κ<sub>A</sub>*/*κ<sub>V</sub>* | 0.7 |  |
| Immune killing half-saturation constant | *h<sub>k</sub>* | 4 × 10<sup>5</sup> | CFU *g*<sup>−1</sup> |
| Burst size | *β* | 100 |  |
| Basal neutrophil recruitment rate | *σ* | 2.25 × 10<sup>5</sup> | h<sup>−1</sup> |
| Neutrophil activation, *B<sub>V</sub>* | *α<sub>V</sub>* | 9 |  |
| Neutrophil activation, *B<sub>A</sub>* | *α<sub>A</sub>* | *γα<sub>V</sub>* |  |
| Neutrophil recruitment half-saturation constant | *h<sub>I</sub>* | 10<sup>7</sup> | CFU *g*<sup>−1</sup> |
| Bacterial loss rate, *B<sub>V</sub>* | *δ<sub>V</sub>* | 0.007 | h<sup>−1</sup> |
| Bacterial loss rate, *B<sub>A</sub>* | *δ<sub>A</sub>* | *λδ<sub>V</sub>* | h<sup>−1</sup> |
| Neutrophil loss rate | *δ<sub>I</sub>* | 0.0833 | h<sup>−1</sup> |
| Viral loss rate | *δ<sub>P</sub>* | 0.07 | h<sup>−1</sup> |

### 4.2 Pathogens invasion before treatment

To characterize the typical infecting pathogen strain before treatment is administered, let us consider the system without phage and only considering the virulent pathogen type, therefore only taking into account *B*_*V*_ and *I*. The relevant fixed point of this system for steering is set (see a more complete derivation in SI Section S1) by the steady densities

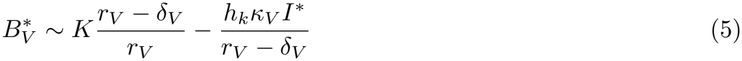

and

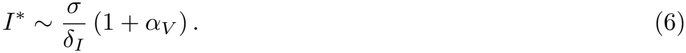

Now, let’s consider the growth rate of a small *B*_*A*_ population into the steady state 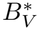, *I*^∗^ in Eqs. (5) and (6). To leading order in *h*_*κ*_*/K* we can show (see SI Section S1) that:

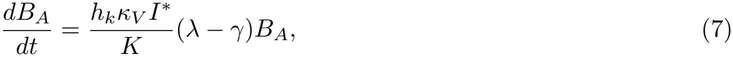

with *λ* = *r*_*A*_*/r*_*V*_ and *γ* = *κ*_*A*_*/κ*_*V*_ . Therefore, the growth of the attenuated bacteria population is driven by the competitive release of the competitor *B*_*V*_ by the immune system, 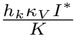, times the relative fitness advantage of *B*_*A*_ with respect to *B*_*V*_, *λ* − *γ*. Therefore, our choice of *γ > λ* produces the scenario, presented in Figure 1 and discussed in the main text, that before treatment *B*_*V*_ has a higher fitness than *B*_*A*_, as the latter cannot invade the system in the absence of phage.

### 4.3 Conditions for steering

When adding phage, viral infection can enable invasion of *B*_*A*_ into the steady state of the system with phage, immune cells and virulent bacteria. We can show (see SI Section S2) that this is possible if:

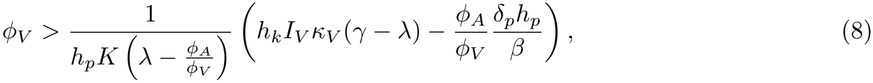

with 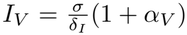. On top of phage enabling *B*_*A*_ invasion, we also need to ensure that the joint phage and immune action can bring *B*_*V*_ below the steering threshold *T* . As shown in SI Section S2, this is the case when

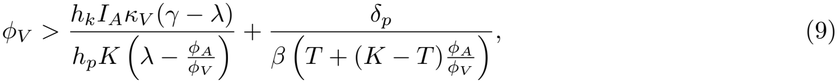

with 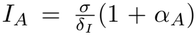. Putting it all together, phage steering requires that both constraints presented above in Eq. (8) and in Eq. (9) hold at the same time, therefore the phage steering condition reads (with *ϕ*_*a*_*/ϕ*_*v*_ *< λ*):

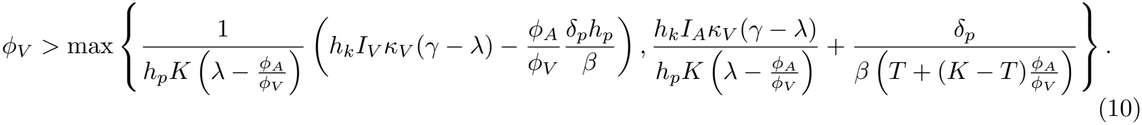

Additionally, we note that for the parameters investigated here the leading terms in Eq. (10) reduce to:

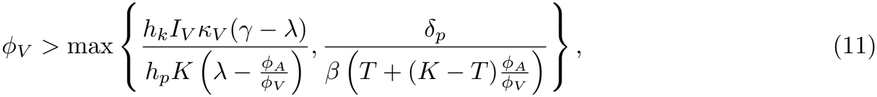

as explained in the Supplementary Text.

### 4.4 Numerical methods

Numerical simulations were run using the variable-step Runge-Kutta method implemented in the ode45 function in Matlab, with an extinction threshold of 10^−3^ *g*^−1^. Initial conditions include 10^4^ *g*^−1^ virulent bacteria and 1 *g*^−1^ attenuated bacteria with immune cells at their bacteria-free equilibrium, *σ/δ*_*I*_ . Viruses are introduced in the system after 200 hours at a density of 10^6^ *g*^−1^.

### 4.5 Data availability

All code is available on github (https://github.com/jpourtois/phage_steering) and will be deposited on Zenodo.

## 5 Author contributions

JDP and JSW conceived of the work. JDP and JM performed the analyses. All authors designed figures and wrote the manuscript.

## 7 Acknowledgements

We are grateful to Paul Turner, Jyot Antani, Noah Houpt and the Turner Lab at Yale and to Ali Fayyaz for their comments and suggestions. This work was funded by the Simons Foundation (MPS-SIP-00930382) and supported by the University of Maryland’s Grand Challenges Grants program. J.S.W. and J.D.P are investigators at the University of Maryland-Institute for Health Computing, which is supported by funding from Montgomery County, Maryland, and The University of Maryland Strategic Partnership: MPowering the State, a formal collaboration between the University of Maryland, College Park, and the University of Maryland, Baltimore.

