## Supplementary Material for "Phage-enabled steering of bacterial pathogens to reduced virulence"

### Supplementary Material: Phage-enabled steering of bacterial pathogens to reduced virulence

#### S1 Pathogens invasion before treatment

The full equations describing our model are:

$$\frac{dB_V}{dt} = \overbrace{r_V(1-\mu)B_V(1-\frac{B}{K})}^{\text{Growth and mutation}} - \overbrace{\frac{\phi_V B_V P}{1+\frac{P}{h_p}}}^{\text{Phage adsorption}} - \overbrace{\frac{\kappa_V I B_V}{1+\frac{B}{h_k}}}^{\text{Immune killing}} - \overbrace{\delta_V B_V}^{\text{Loss}} \tag{S1}$$

$$\frac{dB_A}{dt} = \overbrace{(r_V \mu B_V + r_A B_A)(1-\frac{B}{K})}^{\text{Growth and mutation}} - \overbrace{\frac{\phi_A B_A P}{1+\frac{P}{h_p}}}^{\text{Phage adsorption}} - \overbrace{\frac{\kappa_A I B_A}{1+\frac{B}{h_k}}}^{\text{Immune killing}} - \overbrace{\delta_A B_A}^{\text{Loss}} \tag{S2}$$

$$\frac{dP}{dt} = \overbrace{\frac{\beta P}{1+\frac{P}{h_p}}(\phi_V B_V + \phi_A B_A)}^{\text{Lysis}} - \overbrace{\frac{P}{1+\frac{P}{h_p}}(\phi_V B_V + \phi_A B_A)}^{\text{Adsorption}} - \overbrace{\delta_p P}^{\text{Loss}} \tag{S3}$$

$$\frac{dI}{dt} = \overbrace{\sigma(1+\frac{\alpha_V B_V + \alpha_A B_A}{h_I + B})}^{\text{Recruitment}} - \overbrace{\delta_I I}^{\text{Loss}} \tag{S4}$$

Let us analyze the system before phage treatment is administered and only considering the virulent pathogen type, therefore only considering $B_V$ and $I$. The steady state condition for the immune dynamics $\frac{dI}{dt} = 0$ sets the equilibrium immune density as a function of bacteria density:

$$I^* = \frac{\sigma}{\delta_I}\left(1+\frac{\alpha_V B_V^*}{h_I + B_V^*}\right).$$

Setting $\frac{dB_V}{dt} = 0$ yields $B_V^2 - B_V(K\frac{r_V-\delta_V}{r_V} - h_k) - \frac{h_k K}{r_V}(r_V - \delta_V - \kappa_V I^*) = 0$. We can solve for $B_V$ implicitly as a function of $I^*(B_V)$, and tracing the steps performed in [1], we obtain

$$B_V^* = \frac{1}{2}(K\frac{r_V-\delta_V}{r_V} - h_k) \pm \frac{1}{2}(K\frac{r_V-\delta_V}{r_V} + h_k)\sqrt{1-\frac{4h_k K\kappa_V I^*}{r_V(K\frac{r_V-\delta_V}{r_V}+h_k)^2}}.$$

If

$$K\frac{r_V-\delta_V}{r_V} \gg h_k$$

and

$$K\frac{(r_V - \delta_V)^2}{r_V} \gg h_k \kappa_V I^*(B_V^*)$$

for any value of the equilibrium $B_V^*$, which can at most be as high as the carrying capacity $K$ leading to the sufficient condition

$$K\frac{(r_V - \delta_V)^2}{r_V} \gg h_k \kappa_V \frac{\sigma}{\delta_I}\left(1 + \alpha_V\right),$$

we can Taylor-expand the square root term. Ignoring vanishing terms of order $O(\frac{h_k}{K})$ or higher, we obtain

$$B_V^* = \frac{1}{2}(K\frac{r_V - \delta_V}{r_V} - h_k) \pm \left[\frac{1}{2}(K\frac{r_V - \delta_V}{r_V} + h_k) - \frac{h_k \kappa_V I^*}{r_V - \delta_V}\right].$$

The positive solution reduces to

$$B_V^* \sim K\frac{r_V - \delta_V}{r_V} - \frac{h_k \kappa_V I^*}{r_V - \delta_V} \tag{S5}$$

which under the same assumption used above reduces to $B_V \sim K$. Consequently, since $K \gg h_I$ the corresponding immune steady state reads

$$I^* \sim \frac{\sigma}{\delta_I}\left(1 + \alpha_V\right). \tag{S6}$$

This system has two more fixed points with a much lower $B_V^*$ that can be derived by virtue of the perturbative analysis presented above, by solving for $B_V^*$ in the quadratic equation

$$B_V^* = -h_k + \frac{h_k \kappa_V}{r_V - \delta_V}\frac{\sigma}{\delta_I}\left(1 + \frac{\alpha_V B_V^*}{h_I + B_V^*}\right).$$

For the parameters considered in this paper these fixed points present unphysical negative bacteria densities $B_V^* < 0$, and therefore, apart from the trivial $B_V^* = 0, I^* = 0$ state, the only fixed point realized in this system is the one described in Eqs. (S5) and (S6). In turn this means that an infection of virulent bacteria would start from very small densities. Given that in our model we introduce treatments from high pathogen load close to Eq. (S5), the results presented in our analysis would hold also in the regime allowing for additional fixed points for the $B_V + I$ system. Our choice is consistent with the notion that infections that require phage treatment imply a high pathogen load in the absence of such treatment.

Now, we consider the growth rate of a small $B_A$ population into the steady state $B_V^*, I^*$ in Eqs. (S5) and (S6). The resulting attenuated pathogens time derivative is given by

$$\frac{dB_A}{dt} = \left(r_A\frac{\delta_V}{r_V} - \delta_A + r_A\frac{h_k}{K}\frac{I^*\kappa_V}{r_V - \delta_V} - \frac{\kappa_A I^*}{1 + \frac{K}{h_k}\frac{r_V - \delta_V}{r_V} - \frac{I^*\kappa_V}{r_V - \delta_V}}\right) B_A.$$

Retaining the leading term in the last denominator, and naming $\lambda = r_A/r_V = \delta_A/\delta_V$ and $\gamma = \kappa_A/\kappa_V$, we obtain

$$\frac{dB_A}{dt} = \frac{h_k \kappa_V I^*}{K}(\lambda - \gamma)B_A, \tag{S7}$$

as reported in the main text.

### S2 Conditions for steering

In our analysis, phage treatment starts from the equilibrium of the $B_V + B_A + I$ system. Without phage we have that $B_A^* \ll B_V^*$. Additionally, before phage are added we have $B_V^* \sim K$ and $I^* \sim \frac{\sigma}{\delta}(1 + \alpha_V)$. In the following, we assume that, after adding phage, $I$ dynamics are slow and in the first phase we can set:

$$I = I_V = \frac{\sigma}{\delta}(1 + \alpha_V).$$

In general we also assume that the mutation rate $\mu \ll 1$ as inferred in Marchi *et al.*, 2025 [1].

As phage are added, the dynamics first equilibrate to the equilibrium of the $B_V + P$ system ( $B_V^*$ and $P^*$, with $I = I_V$ and $B_A \sim 0$) before $B_A$ grows to densities comparable to $B_V$. Setting $\frac{dP}{dt} = 0$, the nonlinear phage infection rate $F(P) = \frac{P}{1+\frac{P}{h_p}}$ yields:

$$F(P^*) = h_p - \frac{h_p \delta_p}{\beta(\phi_A B_A^* + \phi_V B_V^*)} \sim h_p - \frac{h_p \delta_p}{\beta \phi_V B_V^*} \tag{S8}$$

We assume that initially $P \gg h_p$, so that $F(P) \sim h_p$. This assumption requires $\frac{\delta_p}{\beta \phi_V B_V^*} \ll 1$. Setting $\frac{dB_V}{dt} = 0$ yields $B_V^2 - B_V(K\frac{\tilde{r}_V}{r_V} - h_k) - \frac{h_k K}{r_V}(\tilde{r}_V - \kappa_V I_V) = 0$, with $\tilde{r}_V = r_V - \delta_V - \phi_V h_p$. From now on, we assume that $\tilde{r}_V > 0$, and therefore $\phi_V h_p < r_V - \delta_V$, which represents the regime most relevant for steering, as the limited phage efficiency hinders a complete elimination of the pathogen population. This equation has a stable fix point at

$$B_V^* = \frac{1}{2}(K\frac{\tilde{r}_V}{r_V} - h_k) + \frac{1}{2}(K\frac{\tilde{r}_V}{r_V} + h_k)\sqrt{1 - \frac{4 h_k K \kappa_V I_V}{r_V(K\frac{\tilde{r}_V}{r_V} + h_k)^2}}.$$

If

$$K\frac{\tilde{r}_V^2}{r_V} \gg h_k \kappa_V I_V, \tag{S9}$$

and

$$K\frac{\tilde{r}_V}{r_V} \gg h_k, \tag{S10}$$

we have

$$B_V^* \sim K\frac{\tilde{r}_V}{r_V} - \frac{h_k \kappa_V I_V}{\tilde{r}_V} \sim K\frac{\tilde{r}_V}{r_V} \tag{S11}$$

The system also admits an unstable fix point governing the condition for monophage therapy pathogens clearance (see [1]), which does not affect phage steering where phage drive $B_A$ to high densities.

The first requirement for steering is that $B_A$ can invade the steady state of the $B_V + P$ system when $B_A$ is rare. Using Eqs. (S8), (S11) and (S10), the condition $\frac{dB_A}{dt} > 0$ reads

$$\phi_V h_p \left( \frac{r_A}{r_V} - \frac{\phi_A}{\phi_V} \right) + \frac{\phi_A}{\phi_V} \frac{\delta_p h_p r_V}{\beta K \tilde{r}_V} + \frac{h_k I_V}{\tilde{r}_V K}(\kappa_V r_A - \kappa_A r_V) > 0,$$

where we explicitly used the fact that from (S11) we have $1 - B_V^*/K \sim \frac{\delta_V}{r_V} + \frac{\phi_V h_p}{r_V} + \frac{h_k \kappa_V I_V}{K \tilde{r}_V}$, and we are perturbatively reintroducing the term $\frac{h_p \delta_p r_V}{\beta \phi_V K \tilde{r}_V}$ from (S8), therefore dropping the assumption

$F(P) \sim h_p$. In order to simplify the algebra, at this point we assume $\delta_V + \phi_V h_p \ll r_V$ and therefore $\tilde{r}_V \sim r_V$, which makes the minimum $\phi_V$ required for $B_A$ invasion linear as a function of $\frac{\phi_A}{\phi_V}$. Renaming $\lambda = r_A/r_V$ and $\gamma = \kappa_A/\kappa_V$, with $\frac{\phi_A}{\phi_V} < \lambda$ we have:

$$\phi_V > \frac{1}{h_p K \left(\lambda - \frac{\phi_A}{\phi_V}\right)} \left( h_k I_V \kappa_V (\gamma - \lambda) - \frac{\phi_A}{\phi_V} \frac{\delta_p h_p}{\beta} \right). \tag{S12}$$

A $\phi_V < \phi^*$ solution exists with $\frac{\phi_A}{\phi_V} > \lambda$, requiring $\frac{\phi_A}{\phi_V} \gg \lambda$ for $\phi^*$ to be positive, yielding a very low $\phi^* \sim \delta_p/\beta K$ which does not contribute to the dynamics observed for relevant parameter ranges.

If this condition is satisfied and $B_A$ invades the $B_V + P$ system, we analyze the full system to address the conditions necessary for steering. Setting $\frac{dB_V}{dt} = 0$ yields

$$r_V \left(1 - \frac{B}{K}\right) - \phi_V F(P) - \frac{\kappa_V I}{1 + \frac{B}{h_k}} - \delta_V = 0, \tag{S13}$$

with $B = B_V + B_A$ representing the total bacteria density. We can repeat the same operation for $\frac{dB_A}{dt} = 0$ and then equate the $F(P)$ terms to obtain a second order equation for $B$ independent of phage densities, which after some algebra reads:

$$B^2 + \left(h_k - K \frac{r_V - \delta_V}{r_V}\right) B + h_k K \left( \frac{r_V - \delta_V}{r_V} + \frac{I \kappa_V}{r_V} \frac{\gamma - \frac{\phi_A}{\phi_V}}{\lambda - \frac{\phi_A}{\phi_V}} \right) = 0. \tag{S14}$$

This admits two fixed points for the total number of bacteria $B^*_{1,2} = \frac{1}{2} \left(K \frac{r_V - \delta_V}{r_V} - h_K\right) \pm \sqrt{\Delta}$, with $\Delta = \frac{1}{2} \left(K \frac{r_V - \delta_V}{r_V} - h_K\right)^2 - h_k K \frac{I \kappa_V}{r_V} \frac{\gamma - \frac{\phi_A}{\phi_V}}{\lambda - \frac{\phi_A}{\phi_V}}$. In the following, it is useful to note that if

$$K \frac{(r_V - \delta_V)^2}{r_V} \gg h_k \kappa_V I \frac{\gamma - \frac{\phi_A}{\phi_V}}{\lambda - \frac{\phi_A}{\phi_V}}, \tag{S15}$$

the expression for $B^*$ can be Taylor-expanded to a simpler form:

$$B^*_{1,2} \sim \frac{1}{2} \left(K \frac{r_V - \delta_V}{r_V} - h_k\right) \pm \frac{1}{2} \left( K \frac{r_V - \delta_V}{r_V} + h_k - 2 h_k \frac{I \kappa_V}{r_V - \delta_V} \frac{\gamma - \frac{\phi_A}{\phi_V}}{\lambda - \frac{\phi_A}{\phi_V}} \right), \tag{S16}$$

where we also used Eq. (S9). Once again this implies two fixed points for the total bacteria density, one at a very small pathogens population size that becomes negative (and therefore biologically unfeasible) when $\frac{I \kappa_V}{r_V - \delta_V} \frac{\gamma - \frac{\phi_A}{\phi_V}}{\lambda - \frac{\phi_A}{\phi_V}} < 1$. The other fixed point reads

$$B^* \sim K \frac{r_V - \delta_V}{r_V} - h_k \frac{I \kappa_V}{r_V - \delta_V} \frac{\gamma - \frac{\phi_A}{\phi_V}}{\lambda - \frac{\phi_A}{\phi_V}}, \tag{S17}$$

which can be close to the carrying capacity $K$ and far more problematic for clinical situations, therefore in the subsequent steering analysis we focus on how to tackle this scenario.

Finally, plugging Eqs. (S17) and (S8) into Eq. (S13), noting that $\delta_V \ll r_V$, we get

$$h_k \frac{I\kappa_V}{K} \frac{\gamma - \frac{\phi_A}{\phi_V}}{\lambda - \frac{\phi_A}{\phi_V}} - \phi_V h_p + \phi_V \frac{h_p \delta_p}{\beta(\phi_A(B - B_V) + \phi_V B_V)} - \frac{\kappa_V I}{1 + \frac{K}{h_k} - I\kappa_V \frac{\gamma - \frac{\phi_A}{\phi_V}}{\lambda - \frac{\phi_A}{\phi_V}}} = 0. \tag{S18}$$

We can then and use Eqs. (S10) and (S15) to simplify this equation, which yields:

$$\beta B_V(\phi_V - \phi_A) + \beta\phi_A K = \frac{\phi_V h_p \delta_p K}{h_k \frac{I\kappa_V}{K} \left(1 - \frac{\gamma - \frac{\phi_A}{\phi_V}}{\lambda - \frac{\phi_A}{\phi_V}}\right) + \phi_V h_p K}. \tag{S19}$$

At this point we can solve for $B_V$ and investigate when the virulent bacteria equilibrium density satisfies the steering condition defined in the main text, $B_V < T$, yielding

$$\phi_V > \frac{h_k I\kappa_V(\gamma - \lambda)}{h_p K \left(\lambda - \frac{\phi_A}{\phi_V}\right)} + \frac{\delta_p}{\beta \left(T + (K - T)\frac{\phi_A}{\phi_V}\right)}, \tag{S20}$$

Since the whole point of this analysis is to investigate when $B_A$ becomes the prevalent pathogen type, here we can set

$$I = I_A = \frac{\sigma}{\delta}(1 + \alpha_A).$$

Putting it all together, phage steering requires that both constraints presented above in Eq. (S12) and in Eq. (S20) hold at the same time, therefore the phage steering condition reads (with $\phi_a/\phi_v < \lambda$):

$$\phi_V > \max \left\{ \frac{1}{h_p K \left(\lambda - \frac{\phi_A}{\phi_V}\right)} \left( h_k I_V \kappa_V(\gamma - \lambda) - \frac{\phi_A}{\phi_V} \frac{\delta_p h_p}{\beta} \right), \frac{h_k I_A \kappa_V(\gamma - \lambda)}{h_p K \left(\lambda - \frac{\phi_A}{\phi_V}\right)} + \frac{\delta_p}{\beta \left(T + (K - T)\frac{\phi_A}{\phi_V}\right)} \right\}. \tag{S21}$$

We note that if the immune cells density does not differ drastically whether the pathogen population is dominated by $B_A$ or $B_V$ and $I_A \sim I_V$ – which is not the case in our study but could happen in other scenarios – the steering condition is encoded in a more compact ecological constraint:

$$\phi_V > \frac{h_k I_V \kappa_V(\gamma - \lambda)}{h_p K \left(\lambda - \frac{\phi_A}{\phi_V}\right)} + \frac{\delta_p}{\beta \left(T + (K - T)\frac{\phi_A}{\phi_V}\right)}. \tag{S22}$$

Additionally, we note that for the parameters investigated here and reported in Table 1 in the main text we have $I_V \kappa_V(\gamma - \lambda)\frac{h_k}{h_p}\frac{\beta}{\delta_p} \gg 1 > \frac{\phi_A}{\phi_V}$. We can also notice that since $I_V \gg I_A$ the second term in Eq. (S21) is smaller than the first term unless $\frac{\delta_p}{\beta\left(T + (K - T)\frac{\phi_A}{\phi_V}\right)} \gg \frac{h_k I_A \kappa_V(\gamma - \lambda)}{h_p K\left(\lambda - \frac{\phi_A}{\phi_V}\right)}$. Therefore the leading terms in Eq. (S21) can be compressed to:

$$\phi_V > \max \left\{ \frac{h_k I_V \kappa_V(\gamma - \lambda)}{h_p K \left(\lambda - \frac{\phi_A}{\phi_V}\right)}, \frac{\delta_p}{\beta \left(T + (K - T)\frac{\phi_A}{\phi_V}\right)} \right\}, \tag{S23}$$

reported in the main text.

### S3 Model with Infected cells

We consider an extended model including infected cells. We use a linear chain of $n$ infected classes, resulting in an Erlang distribution of the latent period with mean $\frac{1}{\eta}$ and coefficient of variation $\frac{1}{\sqrt{n}}$:

$$\frac{dB_V}{dt} = \overbrace{r_V(1-\mu)B_V(1-\frac{B}{K})}^{\text{Growth and mutation}} - \overbrace{\frac{\phi_V B_V P}{1+\frac{P}{h_p}}}^{\text{Phage adsorption}} - \overbrace{\frac{\kappa_V I B_V}{1+\frac{B}{h_k}}}^{\text{Immune killing}} - \overbrace{\delta_V B_V}^{\text{Loss}} \tag{S24}$$

$$\frac{dB_A}{dt} = \overbrace{(r_V \mu B_V + r_A B_A)(1-\frac{B}{K})}^{\text{Growth and mutation}} - \overbrace{\frac{\phi_A B_A P}{1+\frac{P}{h_p}}}^{\text{Phage adsorption}} - \overbrace{\frac{\kappa_A I B_A}{1+\frac{B}{h_k}}}^{\text{Immune killing}} - \overbrace{\delta_A B_A}^{\text{Loss}} \tag{S25}$$

$$\frac{dI_{V,1}}{dt} = \overbrace{\frac{\phi_V B_V P}{1+\frac{P}{h_p}}}^{\text{Adsorption}} - \overbrace{n\eta_V I_{V,1}}^{\text{Infection progress}} - \overbrace{\delta_V I_{A,1}}^{\text{Loss}} \tag{S26}$$

$$\frac{dI_{A,1}}{dt} = \overbrace{\frac{\phi_A B_A P}{1+\frac{P}{h_p}}}^{\text{Adsorption}} - \overbrace{n\eta_A I_{A,1}}^{\text{Infection progress}} - \overbrace{\delta_A I_{A,1}}^{\text{Loss}} \tag{S27}$$

$$...$$

$$\frac{dI_{V,n}}{dt} = \overbrace{n\eta_V(I_{V,n-1} - I_{V,n})}^{\text{Infection progress}} - \overbrace{\delta_V I_{V,n}}^{\text{Loss}} \tag{S28}$$

$$\frac{dI_{A,n}}{dt} = \overbrace{n\eta_A(I_{A,n-1} - I_{A,n})}^{\text{Infection progress}} - \overbrace{\delta_A I_{A,n}}^{\text{Loss}} \tag{S29}$$

$$\frac{dP}{dt} = \overbrace{\beta n(\eta_V I_{V,n} + \eta_A I_{A,n})}^{\text{Lysis}} - \overbrace{\delta_p P}^{\text{Loss}} \tag{S30}$$

$$\frac{dI}{dt} = \overbrace{\sigma(1+\frac{\alpha_V B_V + \alpha_A B_A}{h_I + B})}^{\text{Recruitment}} - \overbrace{\delta_I I}^{\text{Loss}} \tag{S31}$$

where $\eta_V$ and $\eta_A$ are the lysis rates of infected virulent bacteria and infected attenuated bacteria, respectively. We assume that lysis rate is proportional to growth rate ($\eta_A = \lambda\eta_V$). Note that infected cells do not grow and are not targeted by immune cells. We explore this model's dynamics in Figure S5.

### Supplementary Figures

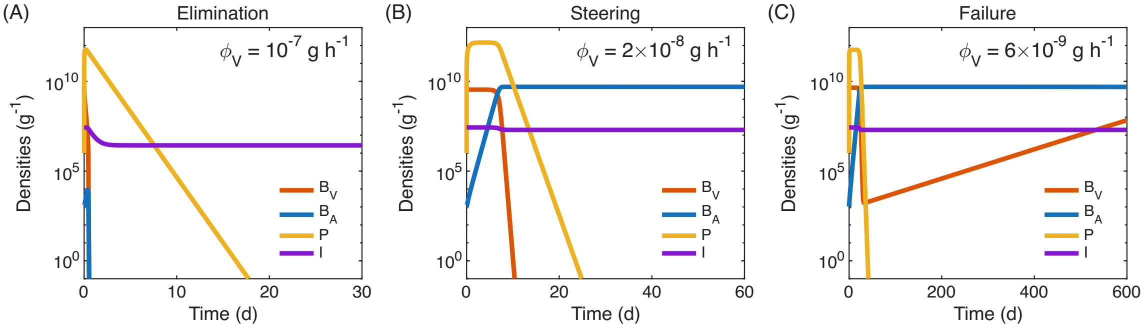



**Figure S1: Dynamics of phage treatment for phage-resistant attenuated bacteria in immunocompetent host.** **(A)** Elimination of virulent bacteria $B_V$ and attenuated bacteria $B_A$ for high adsorption rates to $B_V$ ($\phi_V = 10^{-7}$g h$^{-1}$, $\phi_A = 0$). **(B)** Intermediate adsorption rates to $B_V$ results in steering towards attenuated bacteria ($\phi_V = 2 \times 10^{-8}$ g h$^{-1}$, $\phi_A = 0$). **(C)** Phage-resistant attenuated bacteria cannot be steered by viruses with low adsorption rates to $B_V$ ($\phi_V = 6 \times 10^{-9}$ g h$^{-1}$, $\phi_A = 0$). Parameter values are reported in Table 1.

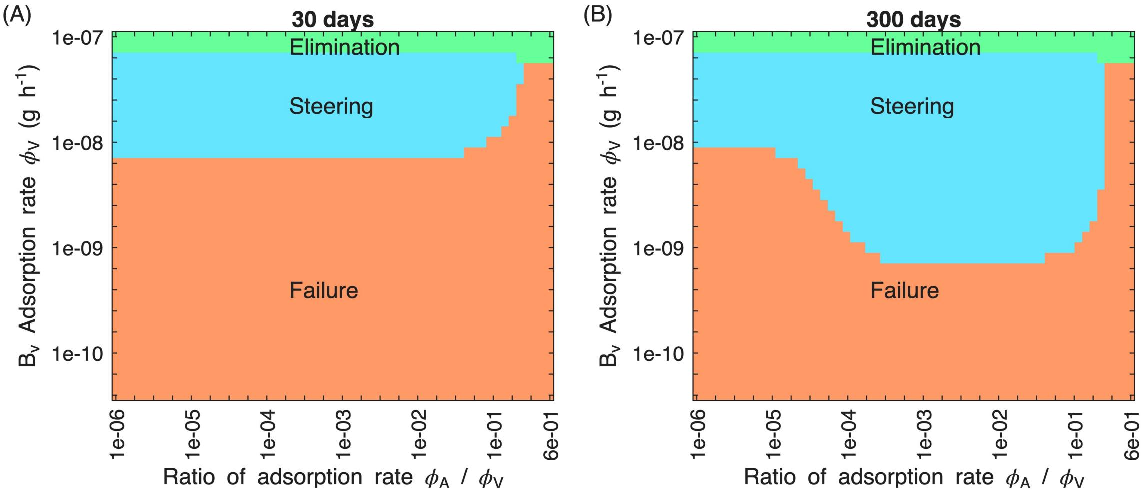



**Figure S2: Dynamical outcomes 30 and 300 days after phage treatment in immunocompetent host.** Steering outcomes across adsorption rate to virulent phenotype and adsorption rate ratio ($\phi_A/\phi_V$). Elimination is defined as both bacterial densities below $10^3$ CFU $g^{-1}$, while steering occurs when the attenuated bacteria population alone is present above $10^3$ CFU $g^{-1}$ and failure occurs when the virulent phenotype remains present above $10^3$ CFU $g^{-1}$ at the end of the simulation. Simulations were run for 30 **(A)** and 300 days **(B)**, and with an extinction threshold of $10^{-3}$ CFU $g^{-1}$. Parameter values are reported in Table 1.

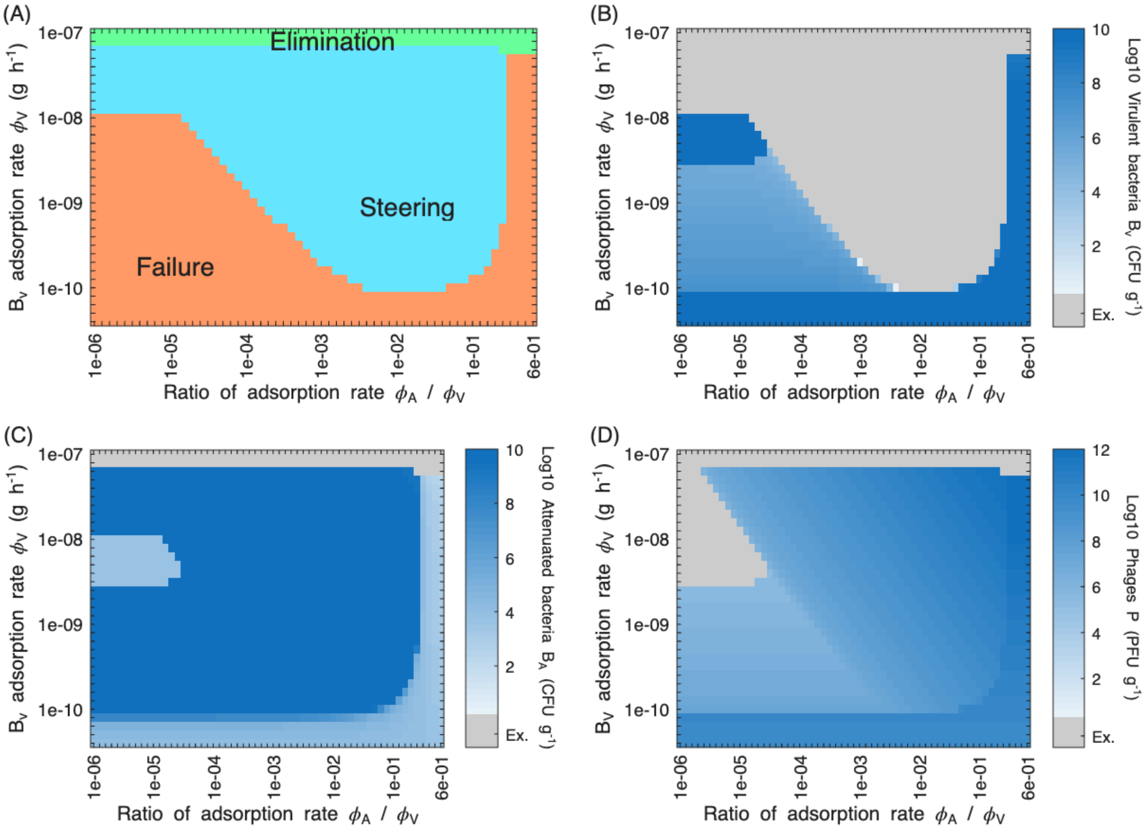


**Figure S3: Treatment outcomes and associated bacterial and viral densities across adsorption rates for immunocompetent host. (A)** Steering outcomes across adsorption rate to virulent phenotype and adsorption rate ratio ($\phi_A/\phi_V$). Elimination is defined as both bacterial densities below $10^3$ CFU $g^{-1}$, while steering occurs when the attenuated bacteria population alone is present above $10^3$ CFU $g^{-1}$ and failure occurs when the virulent phenotype remains present above $10^3$ CFU $g^{-1}$ at the end of the simulation. Simulations were run for 200,000 hours with extinction threshold of $10^{-3}$ CFU $g^{-1}$. **(B)** Virulent bacteria density. **(C)** Attenuated bacteria density. **(D)** Phage density. Parameter values are reported in Table 1.

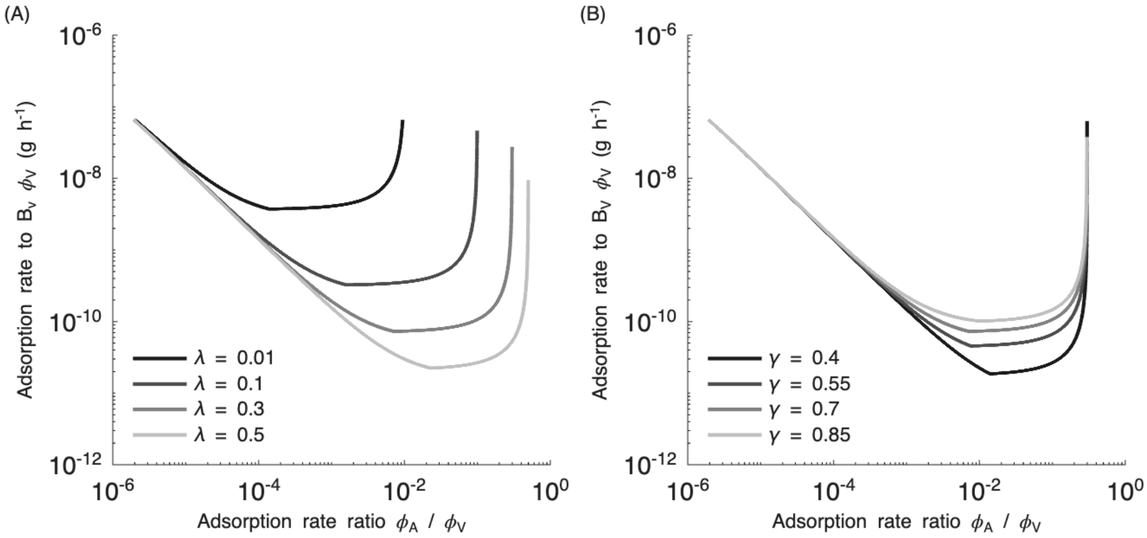


**Figure S4: Effect of attenuated bacteria growth rate and immune clearance rate on minimum adsorption rate $\phi_V$ for steering.** **(A)** Minimum adsorption rate $\phi_V$ (Eq. S23) required for steering across adsorption rate ratio $\phi_A/\phi_V$ decreases with growth rate of attenuated bacteria (and growth rate ratio $\lambda$). **(B)** Minimum adsorption rate $\phi_V$ (Eq. S23) required for steering across adsorption rate ratio $\phi_A/\phi_V$ increases with immune clearance rate of attenuated bacteria (and immune clearance rate ratio $\gamma$). Parameter values are reported in Table 1.

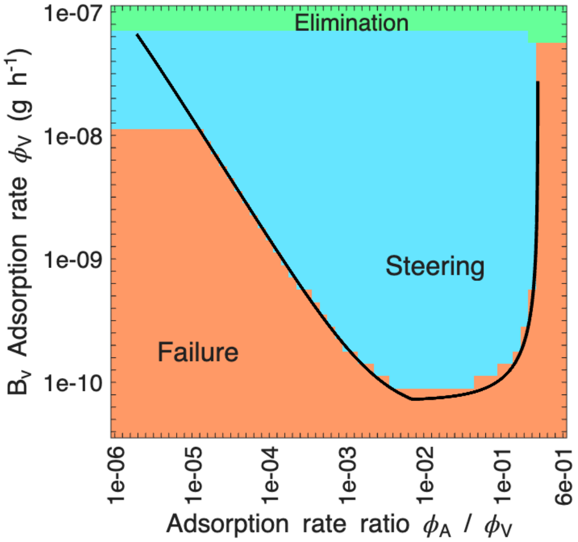


**Figure S5: Dynamical outcomes of phage treatment of immunocompetent hosts given an in vivo model including explicit infected cells.** Infected cells were included with n infected classes, corresponding to a coefficient of variation in latent period of $\frac{1}{\sqrt{n}}$ ($n = 5$, $\eta_V = 1\ h^{-1}$, $\eta_A = \lambda\eta_V$). The black line shows the minimum adsorption rate to virulent bacteria for steering S23 for a model without infected cells. Other parameter values are reported in Table 1.
